# Modeling ecological dynamics via multi-agent systems of microbial metabolism

**DOI:** 10.64898/2026.12.04.771407

**Authors:** Yusuf Keen, Abubakar Abid, Alberto Noronha, Marouen Ben Guebila

## Abstract

Metabolic interactions govern the assembly and dynamics of microbial communities. These interactions are studied computationally through genome-scale metabolic reconstructions which assemble an organism’s biochemical reaction network from annotated genomes and curated databases. The capabilities of each organism are then predicted by optimizing flux through the resulting metabolic network using flux balance analysis (FBA) over a particular phenotype (growth, for example). In this work, we evaluated the capabilities of language models to replicate predictions of a genome-scale metabolic model, with each organism acting as an agent that chooses its exchange with its environment, which is represented by the model context. We first show that prompted single microbial agents were able to recover key metabolic capabilities quantitatively, albeit at a lesser precision than dynamic flux balance analysis (dFBA), over multiple query rounds. Subsequently, by fine-tuning an open-source model on flux envelopes drawn from 897 reconstructions, microbial agents outperformed metabolic models in predicting metabolite concentrations. Our analysis showed that fine-tuning produced flux distributions that are highly consistent with the constraints of the metabolic network at the level of individual reactions. Then, by scaling to bacterial communities, multi-agent systems correctly captured competition as the main driver of interactions in communities, and correctly modeled smooth network dynamics that transition through building, converging, and stabilizing of the community structure over time, which DyMMM (Dynamic Multispecies Metabolic Modeling), a framework based on dFBA, failed to capture. To do so, we built an observability and evaluation system that was derived from ecological theory and adapted to the multi-agent model setting. Taken together, we present a new framework for modeling microbial communities relevant to bioengineering and biomedicine by using multi-agent large language model systems constructed with domain-specific harnesses. We also propose fine-tuning on metabolic knowledgebases as a strategy to build accurate modeling tools for the prediction of intervention effects in microbial communities and for the design of synthetic communities.

## 1 Introduction

Bacteria are ubiquitous in our environment and are central to human health and disease. They are organized into microbial communities that colonize the gut, the skin, and the soil. The composition of the gut microbiota is particularly implicated in inflammatory disease [1], in infection, and in the metabolism of drugs [2]. Beyond the study of naturally occurring communities, there is increased interest in synthetically engineered consortia in bioengineering to produce chemicals and to degrade waste. Therefore, understanding the assembly, stability, and interactions of such communities is a prerequisite for designing interventions for medical and industrial applications [3].

Interactions between species are mainly driven by metabolic exchanges. Bacteria sharing an environment secrete and take up metabolites generated by other species which creates couplings, leading to cooperation and competition, and the emergent behavior of the community as a whole becomes the aggregate of those interactions.

Computationally, communities are studied through the metabolic networks of their members [4]. For each organism, the biochemical reactions are surveyed from curated knowledgebases and assembled into a network, represented by the stoichiometric matrix *S* ∈ R^*m×n*^. The rows of this matrix are the *m* metabolites participating in the *n* biochemical reactions, with *S*_*ij*_ the stoichiometric coefficient of metabolite *i* in reaction *j*. For a reaction *r*_1_ that converts *A* into *B* + *C*, the column of *S* for *r*_1_ holds *S*_*A*,1_ = *−*1, *S*_*B*,1_ = *S*_*C*,1_ = +1, and zero in every other row. Since each reaction involves only a few of the thousands of metabolites present in an organism, *S* is very sparse.

Given *S*, the metabolic capabilities of an organism are studied by solving for the flux *v ∈* R^*n*^ (mmol g^*−*1^ h^*−*1^) carried by each reaction. The rate of change of the internal metabolite concentrations is d**c***/*d*t* = *Sv*, which we assume to be at steady state, so that d**c***/*d*t* = 0 and therefore *Sv* = 0. Adding that each reaction is bounded by thermodynamic constraints (such as direction of flux) and by nutrient availability, flux balance analysis (FBA) selects the flux vector maximizing a biological objective *c*, which is usually biomass production.

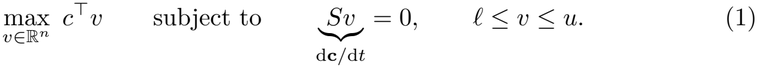

By applying FBA repeatedly over a changing medium for a whole time horizon, this yields dynamic FBA (dFBA), the standard tool for predicting dynamic metabolic behavior, provided by solving the linear program in equation (1).

In this work, we propose to study microbial communities as a system of language model agents, with each species represented by one agent (Fig. 1). The premise is that *S* is itself a reconstruction, with every reaction in it reported in the literature and then curated from a knowledgebase. Therefore, a language model trained on that same literature can carry the information needed to describe the nutrient uptake, secretion, and growth of an organism, and its interactions with other species. In addition to testing single-species agents, and by leveraging recent advances in multi-agent systems, we developed language model agents for microbial communities by combining single-species agents, testing them against metabolic networks for the same species and against ground truth measurements from cultures of the same organisms in a defined nutrient medium.

**Fig. 1.**
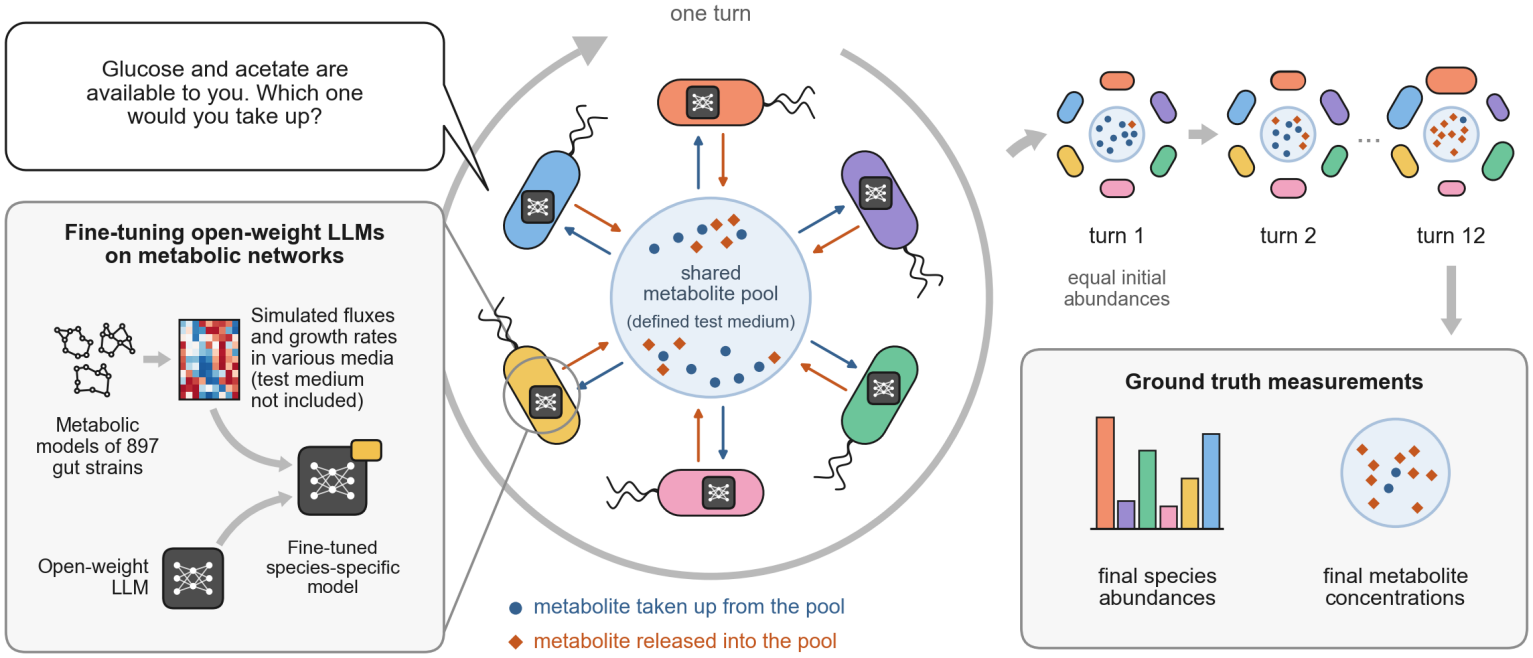
Overview of the framework. Each species of a community is represented by one open-weight language model fine-tuned on fluxes and growth rates simulated from the metabolic models of 897 gut strains in various media (inset). Then, through discrete turns, each species is prompted for metabolite uptake and secretion from a defined medium not included in the fine-tuning strategy (test medium). Species start at equal abundances, and after 12 turns, which cover 48 h, the final species abundances and the final metabolite concentrations are compared with ground truth measurements.

Multi-agent systems built from language models have been applied across biology. They have been proposed as a general instrument for biomedical discovery [5], used to design molecules that were then validated at the bench [6], and evaluated as collaborators on discovery tasks over multi-omic cancer data [7]. The agents take turns reasoning in natural language about a scientific problem, passing arguments between them.

In our setting each agent instead represents one organism, which is compared against the standard constraint-based metabolic model (equation (1)) of that organism’s metabolism. Flux balance analysis and the family of methods around it are long established in health and bioengineering [8, 9]. Even though large language models (LLMs) have been used to improve modeling and reconstruction of metabolic networks [10, 11], here we propose to train LLMs for metabolic tasks, and to leverage recent advances in multi-agent systems as a framework to study the dynamics of microbial communities.

The link between metabolic networks and LLMs is that the stoichiometric matrix of a metabolic model (equation (1)) is first built from a knowledgebase of metabolic reactions. Bacterial genomes are annotated and mapped onto a curated reaction database, then gap-filled and manually verified by expert annotators [12, 13]. These networks, therefore, represent the sum of metabolic knowledge about a particular organism and can guide post-training of language models. It is known, for example, that metabolic models of well-studied organisms in the literature have higher quality and predictive accuracy than those of less-studied organisms. This suggests that large language models can potentially absorb metabolic models (equation (1)) through a well-calibrated post-training procedure (Section 2.1.2).

## 2 Results

### 2.1 Single-agent models

We started the evaluation of single-species agents by comparing their predictions against a measurement of each single organism in a defined medium. We constructed single-species cultures for the 25 bacteria present in the ground truth data, grown in DM38, the nutrient medium used in the experiments, which serves as input to the model context. The agent harness was built on i) defining species capabilities through the LLM’s internal knowledge and ii) modeling the environment through its context. We evaluated language model capabilities for recovering the known metabolic functions of the 25 gut species. In each turn, the agent receives the composition of the medium [14], and is then prompted for the uptake fluxes, secretion fluxes, and growth rate of the organism it represents. The output of the agent is then used to update metabolite concentrations, which are compared to ground truth concentrations measured in culture and to the predictions of a metabolic model for the same organism in the same medium as a baseline.

#### 2.1.1 Prompted agents

In a first stage, we evaluated prompt-based predictions. Each prompt states the rules of the world, an environment report for the current turn listing the available nutrients in mmol L^*−*1^ together with the imposed conditions and the host environment, and the decision request for the agent. The agent is asked to reason in prose and then to end its reply with a single JSON object giving the predicted exchange fluxes with the medium. For each model, and for 12 time steps over the 48 h of the experiment, we compared model predictions against the measurements, which include final metabolite concentrations for four metabolites (butyrate, acetate, lactate, and succinate) and each species’ final abundances (Table 1, Supplementary Note 3). We found that, encouragingly, LLM-based model species were able to recover many of the known metabolic capabilities, demonstrating the potential of language models in predicting microbial metabolism. But they failed to outperform the traditional metabolic network reconstructions in terms of predictive accuracy (Fig. 2). We also found that trajectories of LLM agents prompted over turns are smooth rather than erratic, with biomass and metabolite curves that rise and saturate (Supplementary Note 3.3).

**Table 1.** Model performance against ground truth data for single strains. Here bal. acc. stands for balanced accuracy, *ρ* for the Spearman rank correlation, and sd for standard deviation. Unparsable LLM outputs are outputs that did not respect the pre-specified output format for the flux distribution. ANN is an artificial neural network trained from scratch on the fine-tuning corpus (Supplementary Note 8).

| metric | Llama-3.3-70B | Llama-3.1-8B | Qwen 2.5-72B | Haiku 4.5 | dFBA | ANN control | Llama-3.1-8B fine-tuned |
|---|---|---|---|---|---|---|---|
| butyrate call (bal. acc.) | 0.512 | 0.583 | **0.691** | 0.613 | 0.500 | 0.500 | 0.500 |
| growth rank (*ρ*) | −0.076 | −0.030 | 0.225 | 0.139 | 0.105 | −0.153 | **0.325** |
| growth fold (log<sub>10</sub>) | 1.243 | 0.772 | 0.969 | 1.015 | 0.911 | 1.981 | **0.614** |
| metabolites (log<sub>10</sub>) | 1.329 | 1.021 | 1.234 | 1.126 | 0.845 | 1.091 | **0.748** |
| inside replicate sd | 0.181 | 0.313 | 0.253 | 0.217 | **0.422** | 0.373 | 0.398 |
| mass balanced fluxes | 167/300 | 90/300 | **173/300** | 165/300 | – | – | **173/300** |
| unparsable LLM outputs | 5/300 | 16/300 | 2/300 | 30/300 | – | – | **0/300** |

**Fig. 2.**
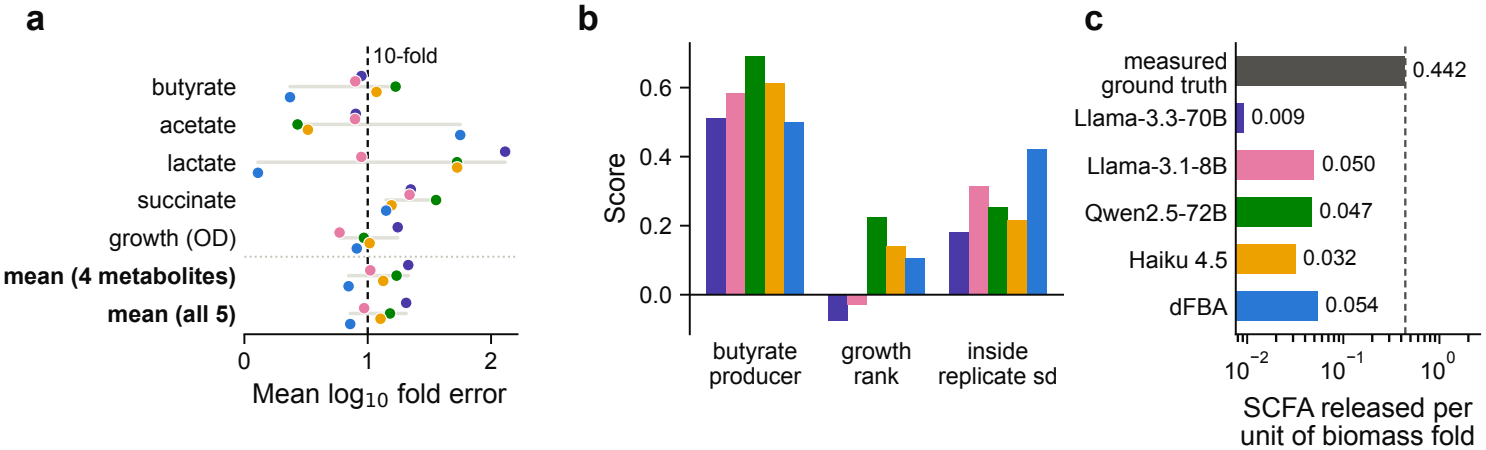
Performance of single-species metabolic agents and models on ground truth measurements. (a) Measurement error for each model on ground truth data, with growth measured as optical density (OD). (b) Additional scores derived from the same measurements. Inside replicate sd is the fraction of predicted metabolite concentrations within one standard deviation (sd) of the replicate mean. (c) Carbon allocation as short-chain fatty acid (SCFA) released per unit of biomass fold, against the ground truth as a dashed line.

To obtain these results, we want to highlight that as published, all gut bacteria metabolic models we used as a baseline (25/25) had growth profiles on reference human diets but only 1/25 grew on the test medium DM38, even though experimental evidence in ground truth data shows growth. We have therefore gap-filled these reconstructions by adding metabolite transport reactions using knowledge from the literature about these species, taking DM38 growth from 1 to 25/25 species, as reported by experiments [14]. This curation informed our next steps, because it showed that i) metabolic models are a condensed representation of the literature and ii) a model’s quality depends directly on the completeness of the literature it ingests.

To further evaluate the models and test the reconstructions’ accuracy, we tested two behaviors that bacteria are known to display and that require precise quantitative knowledge of metabolism.

The first behavior is diauxic growth, that is, when a bacterial species is offered two carbon substrates, it consumes the preferred one first and switches to the less preferred one only when the first is exhausted. We tested our metabolic models as a baseline and LLM-based agents on this behavior. This behavior is defined by *Escherichia coli* aerobic growth on glucose as the sole carbon source, then switching to acetate when glucose is exhausted, exhibiting a two-phase growth curve with a lag between them. The signature is two exponential segments split by a plateau, with *µ*_2_ *< µ*_1_. The dynamic metabolic model (dFBA) was able to model the diauxic growth curve (0.846 g L^*−*1^), consumed the acetate it produced, and made 22.0% of its final biomass after glucose was entirely consumed, whereas only one prompted model (Haiku 4.5) reproduced the phenotype and made about 40% of its final biomass after glucose was depleted (Fig. 3a–c).

**Fig. 3.**
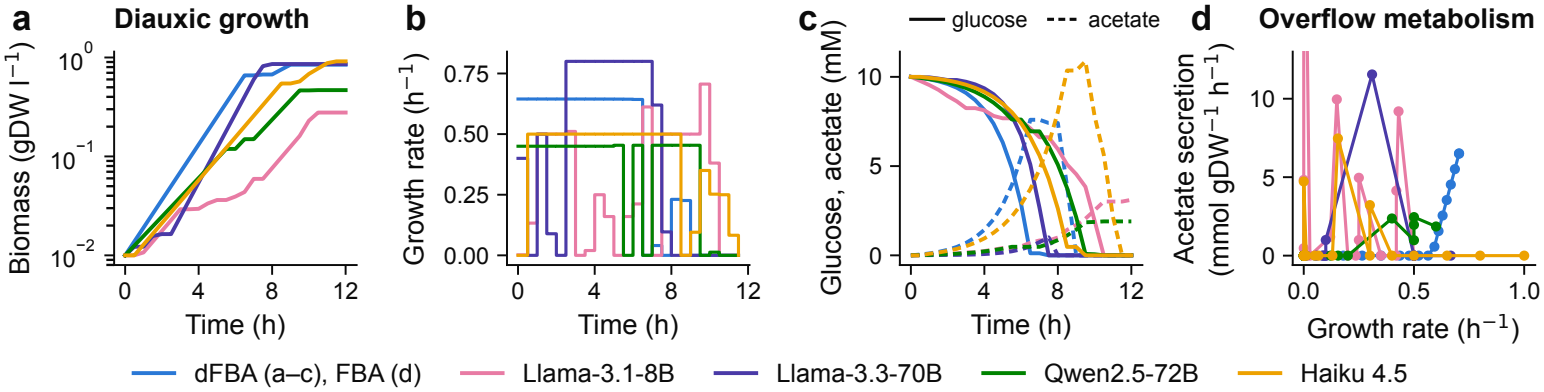
Prediction of diauxic growth and overflow metabolism for each model. (a–c) Diauxic growth, including biomass, growth rate, and the substrates with glucose (solid) and acetate (dashed). Haiku 4.5 and dFBA satisfy the diauxic signature, visible in (c) as the only acetate curves that rise and then drop to zero. (d) Overflow metabolism plotted against growth rate. In this case, only FBA reproduces the overflow metabolism. Full results for this figure are presented in Supplementary Note 4.

A second peculiar phenotype is overflow metabolism, in which bacteria such as *E. coli* excrete acetate in the presence of oxygen. Its characteristic signature represents an elbow-shaped curve of acetate excretion against growth rate, which is flat at zero up to a critical rate and then rises linearly [15]. FBA was able to reproduce the elbow-shaped curve, with acetate exactly zero up to *µ*_*c*_ and then increasing linearly. Conversely, no agent produced this complex behavior (Fig. 3d).

These results highlight that the amount and quality of internalized knowledge may be a lever in building the next generation of bacterial metabolism models because i) refining metabolic models with literature-based gap filling has unlocked their full functional capabilities and because ii) larger LLMs (Haiku 4.5) were better able to recapitulate complex behaviors. Consistent with this, in a pilot with one model family at five sizes, the agreement between proposed fluxes and FBA increased with model size and was highest for the best-studied organism (Supplementary Fig. 1).

#### 2.1.2 Fine-tuning on genome-scale metabolic models

Previous experiments showed that metabolic models carry signal that is not included by the prompted LLM agents. They recovered both of the particular phenotypes above, and across the measured ground truth metabolite concentrations, they were more accurate than the prompted agents. As stated previously, a metabolic model is also the literature written in a mathematical format, since every reaction in the stoichiometric matrix *S* has support in a curated literature source. Therefore, training a language model on a metabolic network can be a way of distilling that curated literature knowledge.

#### 2.1.3 Corpus

To fine-tune LLMs for metabolic functions, we constructed a corpus covering 897 gut strains across three input diets (Western, Mediterranean, and High-Fiber), with each strain and diet pair sampled first at the base medium and then under single-nutrient dropouts, which remove one nutrient component from the diet and leave everything else fixed. We then ran flux variability analysis (FVA), which predicts intervals of secretion/uptake to estimate along with the point estimates from pFBA, the L1-regularized implementation of FBA.

To evaluate our strategy, we held out the 25 evaluation strains present in the ground truth data, and we dropped 67 strains sharing a genus–species with them (8.3% of the data). We also did not include DM38 as a medium in our training data set. Therefore, neither the organism nor the medium was seen by the model in fine-tuning.

#### 2.1.4 Training

We trained Llama-3.1-8B-Instruct with low-rank adaptation (LoRA) at *r*=32, *α*=16 and dropout 0.05, for one epoch at learning rate 2 *×* 10^*−*4^ on a cosine schedule with an effective batch of 64. Validation loss was minimal at step 300 of 843 (0.1199) and rose 5.8% by the end.

#### 2.1.5 Result

The single-species fine-tuned bacterial model had better overall performance than either metabolic or prompted agents, with growth ranking 0.325 against 0.105, while producing well-formed chemistry at the same rate as the best prompted model (57% mass balanced) and being the only model without unparsable outputs. These results were robust to alternative definitions of performance metrics (Supplementary Table 6). In other words, fine-tuning made the LLM’s output of exchange fluxes more consistent with the constraints of the metabolic network’s linear program. In fact, the realizable fraction of these LLM fluxes rose from 0.868 to 0.928 with respect to the base model at the level of individual reactions (Supplementary Note 5).

To separate the contribution of the LLM from the contribution of the training corpus, we trained a non-language model control on the same corpus (Supplementary Note 8), as a control. This control is based on an artificial neural network (ANN) that receives the composition of the medium and the genus and species names of the organism as numerical inputs, and predicts the same outputs as the fine-tuned LLM, that is, the exchange fluxes and the growth rate. On held-out strains in the training set, the ANN was able to predict the outputs of the metabolic models. However, it was not able to transfer to the unseen species, where it had a higher error than the fine-tuned LLM for metabolite concentrations (1.091 against 0.748) and for growth fold (1.981 against 0.614, Table 1).

### 2.2 Multi-agent bacterial communities

Having shown that LLMs provide meaningful representations of microbial metabolism by combining biochemical stoichiometry with reasoning on literature over complex metabolic phenotypes, we now turn our attention to modeling microbial communities. Because our ground truth data contains communities of multiple bacteria ranging from *n* = 2 to *n* = 25 (all species), we evaluated on the same outputs as before, using the final metabolite concentrations, and the final relative abundances of each species. We modeled each organism by one agent, and coupled species only through the shared metabolite pool, where one language model stands for one bacterium, with the model’s context window being the bacterium’s environment. Therefore, the LLM context window captures the organism’s environment, while the model itself plays the part of the cell’s internal metabolism to decide uptake and release fluxes from the medium. Finally, a community is represented by *n* models sharing one metabolite pool, and the only channel between any two species is the set of metabolites they release and take up in the medium. In this setting, ecology appears only through biochemical interactions.

In our benchmark, we ran the same three LLMs, a fourth fine-tuned version, and a metabolic community model using the medium composition as input. To detect interactions (competition or cooperation), we compared final composition and the pairwise interaction coefficient (*ε*_*i* | *j*_ = *a*_*i* | *j*_/*a*_*i*|∅_), the final abundance *a*_*i* | *j*_ that species *i* reaches beside partner *j* divided by its abundance *a*_*i*|∅_ in monoculture, with values above 1 representing cooperation and values below 1 representing competition.

We found that over 12 turns of 4 h each, multi-agent models of bacteria were able to establish complex interaction networks, with competition dominating the interactions as expected. Cooperation, however, was much rarer and more difficult to predict as the number of participants grew (Fig. 4).

**Fig. 4.**
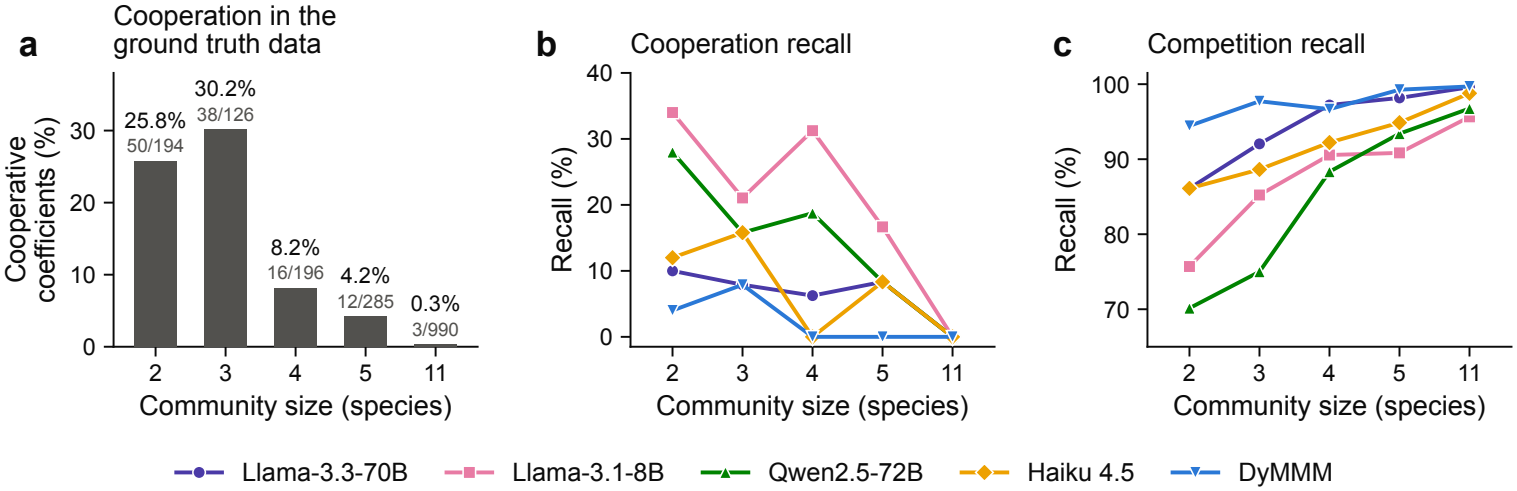
Competition and cooperation in multi-agent bacterial communities. (a) Cooperation is subject to large class imbalance as *n* increases. Counts in (a) give the cooperative coefficients at each community size. (b–c) Recall scores on each interaction type, with competition dominating interactions.

Because traces of reasoning for each model are recorded in every turn, interaction networks can be derived from them at each round, to identify cooperation and competition patterns. Using *n* = 5 as an example, we tracked the assembly over time for both Llama-3.3-70B and Haiku 4.5. We found that LLM-based bacterial communities assemble over time, reaching 4.5 to 11.3 cross-feeding edges per turn at community size 5 and holding that pattern over a few rounds (Fig. 5).

**Fig. 5.**
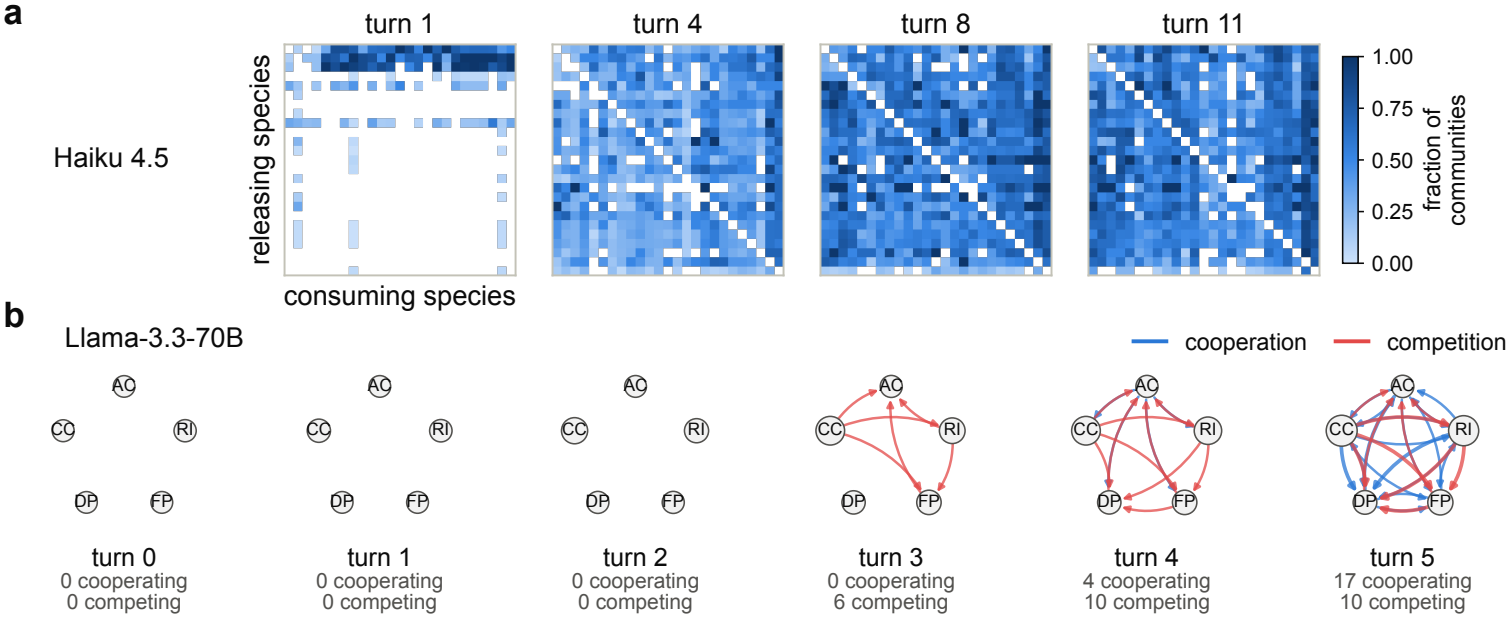
Assembly of cross-feeding (cooperation) and competition in two agent-based models. Top, Haiku 4.5 cross-feeding as adjacency matrices at four turns over the 90 *n* = 11 communities, species in rows secrete metabolites that species in columns consume, shaded by the fraction of communities that support that edge. Bottom, Llama-3.3-70B on one *n* = 5 community of AC, CC, DP, FP and RI (Supplementary Note 2) over the first six turns. Blue *A → B* means *B* consumed a metabolite released by *A* in the last turn, and red *A → B* means a metabolite was not available to *B* and consumed by *A* in the previous turn. Under each panel, the numbers of cooperating and competing edges are given. Competition appears first, at turn 3, then cross-feeding at turn 4 (Supplementary Note 6). Node size is proportional to relative abundance.

However, models of metabolic communities using DyMMM, a framework comparable to dFBA for multiple species, reached a comparable density but only after two time steps and then reached a non-steady state equilibrium (Supplementary Fig. 6). Taken together, these simulations show that LLM-based bacterial communities not only produce valid final community compositions with respect to experimental data but can also help reverse engineer the intermediate steps that build the interaction network. As such, they can be a valuable tool for understanding the construction and dynamics of microbial communities.

#### 2.2.1 Ecology-driven evaluation of multi-agent bacterial interactions

In building multi-agent systems for bacterial communities, it is crucial to evaluate metrics and structures derived from domain knowledge. We have compared our models against ground truth data, including species abundances, their share of the community, and the magnitude of cooperation or competition (*ε*). However, these comparisons cannot validate our trajectory modeling process, because temporal data is missing. This process is therefore under-determined, and multiple competing or implausible constructions can lead to the same final result.

Independently of the accuracy of their predicted abundances, we additionally evaluated the models on a different ecological criterion that real gut communities satisfy.

The constraint was established for the human microbiome [16], and relates the overlap between two communities (the share of abundance in the species that both contain) to their dissimilarity calculated as the square root of the Jensen–Shannon divergence between the two final abundance vectors. In real communities, dissimilarity decreases as overlap increases, because communities that share species converge on a shared abundance composition.

We restricted our testing to communities of 11 to 15 members because this is the only setting in which every pair is present and which had variable overlap to enable accurate computing of dissimilarity. In this setting, the ground truth data shows the constraint cleanly (dissimilarity decreases with overlap, with a slope of *−*0.284). As a control, we constructed a shuffled null in which compositions are permuted between communities of equal size. This destroys the link between species content and abundance to rule out that a negative slope arises from sampling alone [17].

First, we found that empirically measured ground truth data in communities satisfies this constraint. Ground truth measured communities give a slope of *−*0.284, while a null formed by the shuffled community composition has a slope of +0.002 (Fig. 6). We also found that DyMMM communities (+0.111) do not satisfy the constraint.

Next, we found that LLM-based agent communities satisfy it for the whole 48 h run. Llama-3.3-70B gave *−*0.348 and Llama-3.1-8B *−*0.374, against nulls of +0.155 and +0.119. Because every community begins from the same initial condition, with equal abundances, any structure observed after 48 h of simulation must arise from the dynamics. As an additional control, we verified that the composition at *t* = 0 is uniform and pairwise dissimilarity is identically zero.

**Fig. 6.**
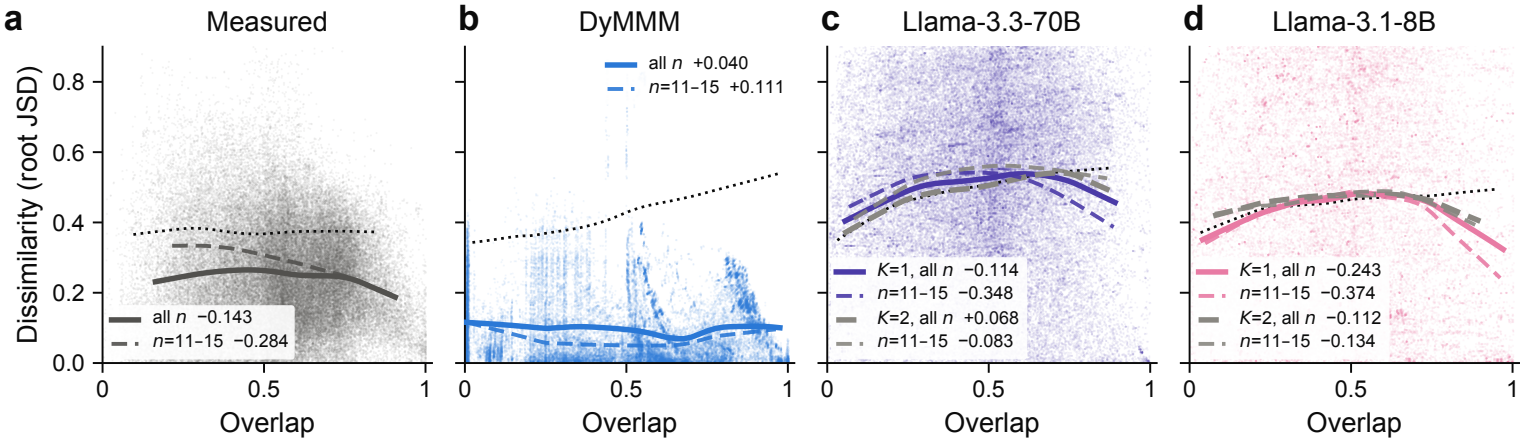
Dissimilarity–overlap at communities of size 11 to 15. Dissimilarity is the square root of the Jensen–Shannon divergence (root JSD) between the abundances of the species that two communities share. A curve falling at high overlap is the universality reported for real communities [16]. Dotted is the shuffled null, the same data with compositions permuted between communities of equal size. Ground truth data satisfies the constraint and DyMMM does not. Both language models satisfy it over a 48 h run. The keys give the slope of each curve at high overlap, with self-pairs excluded.

In other words, our multi-agent system was able to recover the structure of the ecology. We also show that it is able to capture accurate metabolite concentrations and final relative abundances, particularly for the model fine-tuned on metabolic network reconstructions (median log_10_ error of 0.631, Table 2), better than FBA-based metabolic community models, MICOM (1.482) and DyMMM (1.354).

**Table 2.**
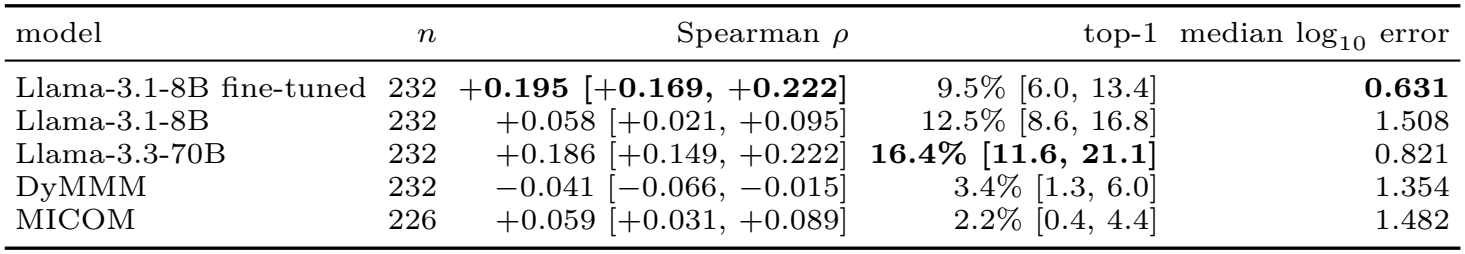
Performance of multi-agent bacterial communities on ground truth data for *n* = 11 to 15, on the 232 communities with replicates. Spearman *ρ* and top-1 are means over communities with bootstrap 95 % intervals, and the error column is the median over species of | log_10_(predicted*/*measured)|. MICOM did not reach a solution for six of these communities.

| model | *n* | Spearman *ρ* | top-1 | median log<sub>10</sub> error |
|---|---|---|---|---|
| Llama-3.1-8B fine-tuned | 232 | **+0.195 [+0.169, +0.222]** | 9.5% [6.0, 13.4] | **0.631** |
| Llama-3.1-8B | 232 | +0.058 [+0.021, +0.095] | 12.5% [8.6, 16.8] | 1.508 |
| Llama-3.3-70B | 232 | +0.186 [+0.149, +0.222] | **16.4% [11.6, 21.1]** | 0.821 |
| DyMMM | 232 | −0.041 [−0.066, −0.015] | 3.4% [1.3, 6.0] | 1.354 |
| MICOM | 226 | +0.059 [+0.031, +0.089] | 2.2% [0.4, 4.4] | 1.482 |

## 3 Discussion

Genome-scale metabolic networks can predict bacterial metabolism accurately, and they have been the standard method in bioengineering and in biomedicine. They extend naturally to communities because metabolic interactions shape community compositions [18]. Therefore, models of metabolism can represent community assembly from the ground up.

Metabolic model reconstructions are also a form of compression. Every reaction in the biochemical reaction network represented by the stoichiometric matrix *S* was derived from genome annotation and the literature, and was then curated into a database. Therefore, a reconstruction represents in mathematical format the genetic and literature knowledge about a species. Because language models compress a large body of knowledge, acquired in part from the open literature, we hypothesize that both representations can interact and serve as compressed forms of biological knowledge.

In the first direction (LLM *→* metabolic model), we showed that the published reconstructions were incomplete, with only 1 of 25 AGORA2 models growing on the DM38 medium as published, even though all 25 organisms experimentally grow in that medium. We debugged the reconstructions until all 25 grew, by annotating missing transport reactions from the literature and by gap-filling missing reactions. This gap highlights the sort of knowledge that can be missing in draft reconstructions.

In the other direction (metabolic model *→* LLM), fine-tuning a language model on a metabolic model improved its ability to recapitulate metabolic capabilities of bacterial strains. The metabolic model here aggregates literature knowledge about microbial metabolism, which improved the language model’s performance on metabolite concentrations, highlighting the synergy both modeling types can achieve. We also showed that fine-tuning an open-weight model on the output of a constrained optimization over a stoichiometric matrix produced fluxes that are highly consistent with the linear program at the level of individual reactions.

In our multi-community approach, we put the metabolic knowledge in the individual agents through fine-tuning, then coupled them only through the metabolite exchange, which revealed higher-order emergent ecological behaviors from these simple rules. To benchmark our approach, we only included bottom-up mechanistic models as baselines, recognizing that other modeling approaches, such as data-driven models [19], could provide higher predictive performance albeit at the cost of mechanistic interpretability. As a result, absolute accuracy was low, with model performance of Spearman *ρ* near 0.3 against measured composition (for *n* = 12 communities). A statistical model trained on these communities, which maps species’ genetic features to community function, shows high predictive power in cross-validated splits for metabolite concentrations [20], reporting correlations between *−*0.09 and 0.30 for a community constraint-based model, which is in line with our observations.

Taken together, we propose multi-agent systems of microbial metabolism as a new tool to model community formation and emergent behaviors, with direct applications to health and biotechnology. Future work will build computational infrastructure for modeling microbial communities by increasing the number of communities modeled at scale, by fine-tuning each species separately to enable discoveries in biology and medicine.

## 4 Methods

### 4.1 Ground truth data

To compare model predictions with experimental data, we used data from well-defined bacterial mono and co-cultures [14] for 25 species (Supplementary Note 2), grown in DM38, a chemically defined medium, giving 212 clean wells with 3 to 22 replicates per species. Each well reports growth, measured as optical density at 600 nm (OD600) and used throughout as the proxy for biomass, together with the concentrations of acetate, butyrate, lactate and succinate after 48 h of culture.

### 4.2 Benchmark procedure

We first tested our setting on single-species cultures. We compared models of bacterial growth by testing their predictions against the ground truth data set. For LLM-based agents, the context represents a single well-stirred patch of 1 mL to mimic a deep-well plate (flask). Then, we fixed the time horizon to 48 h and divided it into *K* steps (rounds). To simulate rounds of 4 h each, we set *K* = 12. In the initial step, bacteria are inoculated at equal uniform density. Then in subsequent steps, the agent receives a rendered description of its chemical environment, proposes exchange fluxes and a growth rate, and a validator verifies the proposal for physical consistency and metabolite balance across the proposed fluxes. As a baseline, we also compared against predictions from metabolic models run through FBA. These models are solved for the whole time horizon at every integration substep, which is referred to as dFBA in the static optimization (SOA) implementation [21].

We then tested our setting in communities of bacteria sharing one metabolite pool. For LLM-based agents, we placed every member of a community in one well-stirred flask and modeled each species as its own agent (Fig. 1). Each agent sees the pooled metabolite concentrations, and makes decisions, that is, uptake/secretion of metabolites, based on its environment and on internal capacities and state. Communication between agents therefore occurs through metabolite exchange. As a metabolic model baseline, we used the Dynamic Multispecies Metabolic Modeling (DyMMM) framework [22] to model communities dynamically using metabolic models of bacteria, which represents the single model dFBA counterpart for community models, as well as the MICOM [23] framework (Supplementary Note 1).

### 4.3 Metabolic models

As a baseline, we employed dFBA to model the metabolic behavior for single species. dFBA obtains species *i*’s exchange fluxes **v**_*i,t*_ by solving equation (1) once per step with the species’ *S*_*i*_ and *c*_*i*_, and with lower bounds ***l***(**m**_*t*_, *X*_*i,t*_) set by resource availability in the medium, where **m**_*t*_ ∈ R^*M*^ holds the concentrations of the *M* metabolites at step *t* and *X*_*i,t*_ is the biomass of species *i*. The horizon *T* = 48 h is divided into *K* steps of Δ*t* = *T/K*. We used metabolic models from AGORA2 [24], a resource of genome-scale metabolic reconstructions for human gut microorganisms.

### 4.4 LLM-based species agents

We used Llama-3.3-70B, Llama-3.1-8B and Qwen2.5-72B as open-weight base models, together with Claude Haiku 4.5 as a closed-weight comparison, and ran them in two tiers. In the first tier the models are only prompted. Each agent is given the name of its organism, a description of the flask and the composition of the medium, and the instruction to commit to a metabolic strategy for the coming interval. In the second tier, we fine-tuned an open-weight model, Llama-3.1-8B, on flux vectors produced by microbial metabolic models to instill metabolic knowledge in the LLM and improve its predictive power. We then compared Llama-3.1-8B before and after fine-tuning for a set of metabolic tasks. Let *ρ*_*i*_ render the flask as text and let *g*_*θ*_ be a language model with weights *θ*. An agent’s flux decision is

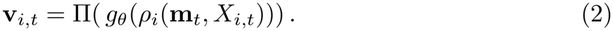

The validator Π is a set of functions that verify that the flux distribution proposed by an LLM respects a pre-specified output format (a JSON object with a specified format) and that the proposed fluxes respect mass balance, as an availability constraint for nutrients in the medium. This basic check allows downstream analyses, including dynamic simulation, to run consistently.

### 4.5 Modeling temporal dynamics

For both the LLM-based species and the classical metabolic model, the environment is updated after each time step/round,

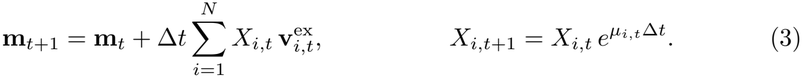

This setting corresponds to the SOA implementation for dynamic metabolic modeling. In the multi-species community setting and because LLM-based agents have no access to other agents’ states, the interactions are only determined over a shared pool. Competition and cross-feeding are therefore induced by equation (3), which allows estimating interaction networks between species.

### 4.6 Model access

The prompted open-weight models (Llama-3.3-70B-Instruct, Llama-3.1-8B-Instruct and Qwen2.5-72B-Instruct) were queried through the Hugging Face inference API, and Claude Haiku 4.5 (`claude-haiku-4-5-20251001`) through the Claude API. The fine-tuned model was run from the Hugging Face release of Llama-3.1-8B-Instruct after LoRA fine-tuning.

## Data and code availability

This work uses published measurements of bacterial cultures [14] and public genome-scale reconstructions [24]. The prompts, code, and community compositions for model training and evaluation are available at https://github.com/marouenbg/metabco.

## Acknowledgements

M.B.G. acknowledges the support of the Fatima Institute for Global AI Research (https://fatima.institute/) through its research fellowship program.

## Author contributions

Conceptualization, M.B.G. and Y.K. Methodology, M.B.G., Y.K. and A.N. Software and formal analysis, M.B.G. and Y.K. Investigation, M.B.G. and Y.K. Writing, M.B.G., A.A., A.N. and Y.K.

## Supplementary information

Supplementary Notes 1–8, Supplementary Figs. 1– 7 and Supplementary Tables 1–6.

