## Supplementary Information for "Modeling ecological dynamics via multi-agent systems of microbial metabolism"

#### Supplementary Note 1 Flux balance analysis methods

Flux balance analysis (FBA) takes as input a stoichiometric matrix $S \in \mathbb{R}^{m \times n}$ over $m$ metabolites and $n$ reactions, and estimates a flux vector $v \in \mathbb{R}^n$ by optimizing for:

$$\mathcal{F} \;=\; \{\, v \;:\; Sv = 0, \;\; v_{\min} \le v \le v_{\max} \,\}, \tag{1}$$

where the constraint $Sv = 0$ imposes steady state (no internal metabolite accumulates) while the bounds represent reaction capacity inferred from nutrient concentration or from thermodynamics.

The main techniques used are as follows:

##### *FBA.*

Finds the flux vector that maximizes a biomass objective over $\mathcal{F}$:

$$\mu^\star \;=\; \max_{v \in \mathcal{F}} \; c^\top v, \tag{2}$$

with $c$ an indicator vector selecting the biomass reaction in the network. As a linear program (LP), FBA returns a growth rate $\mu^\star$ and one flux vector satisfying the constraints, but the optimal set

$$\mathcal{F}^\star \;=\; \{\, v \in \mathcal{F} \;:\; c^\top v = \mu^\star \,\} \tag{3}$$

is generally not a singleton.

##### *pFBA.*

Parsimonious FBA (pFBA) breaks the tie in Supplementary equation (3) by minimizing total flux:

$$v^{\mathrm{pFBA}} \;=\; \operatorname*{arg\,min}_{v \in \mathcal{F}^\star} \; \sum_{j=1}^{n} |v_j|, \tag{4}$$

which represents a second LP solved over the optimal set determined by a standard FBA. This approach picks a single, reproducible solution, based on arguments of parsimony (Section 2.1.1).

##### *FVA.*

For each reaction $j$, we solve two LPs as follows:

$$v_j^{\min},\, v_j^{\max} \;=\; \min_{v \in \mathcal{F}_\gamma} v_j, \;\; \max_{v \in \mathcal{F}_\gamma} v_j, \qquad \mathcal{F}_\gamma = \{\, v \in \mathcal{F} : c^\top v \ge \gamma\, \mu^\star \,\}. \tag{5}$$

FVA returns an interval per reaction representing the minimal and maximal flux each reaction admits.

##### ***dFBA.***

Dynamic FBA is the time-dependent version of FBA in which we apply FBA repeatedly over time in discrete time intervals, by updating the medium from the uptake fluxes of the previous interval. Writing $X$ for biomass and $C_i$ for the concentration of extracellular metabolite $i$, each step integrates to the following:

$$X(t + \Delta t) = X(t)\, e^{\mu(t)\Delta t}, \qquad C_i(t + \Delta t) = C_i(t) + v_i(t)\, X(t)\, \Delta t, \tag{6}$$

with $v_i < 0$ for uptake. At the next step, it re-solves Supplementary equation (2) against bounds recomputed from the new $C_i$. We used the static optimization approach (SOA) [21], which adds a rate-of-change bound as follows:

$$\left| v_j(t) - v_j(t - \Delta t) \right| \;\leq\; \dot{v}_{\max}\, \Delta t \qquad \forall j, \tag{7}$$

This bound reflects a finite enzyme synthesis rate.

Basically, dFBA constrains (Supplementary equation (7)) how fast a flux may change between time steps allowing both simulations of smooth and non-smooth flux trajectories as follows:

$$|v_i| \;\leq\; \frac{C_i(t)}{X(t)\, \Delta t} \qquad \text{for any } i \text{ being taken up}, \tag{8}$$

which prevents a culture consuming more of a metabolite than is available in the medium.

##### ***MICOM.***

MICOM [23] is a steady-state community model. It first maximizes the growth rate of the community, and then, at a fixed fraction of that optimum (the trade-off, set here to 0.5), it finds the individual growth rates with the smallest sum of squares, which penalizes solutions in which a few members grow at the expense of the others. To compare it with the other models over the 48 h batch, we re-solved the cooperative trade-off at every integration step, with the abundances set to the current biomass of each species, and updated biomass and metabolite concentrations as in Supplementary equation (6). We also bounded the total uptake of each metabolite by the community to the amount available in the shared pool, as in Supplementary equation (8). We used the same reconstructions, medium, uptake bounds, and integration steps as for DyMMM. MICOM did not reach an optimal solution for 6 of the 232 communities, which are not included in its results.

### Supplementary Note 2 Microbial species in community models

| code | species and strain | code | species and strain |
| --- | --- | --- | --- |
| AC | *Anaerostipes caccae* DSM 14662 | CC | *Coprococcus comes* ATCC 27758 |
| BA | *Bifidobacterium adolescentis* ATCC 15703 | CG | *Clostridium asparagiforme* DSM 15981 |
| BC | *Bacteroides caccae* ATCC 43185 | CH | *Clostridium hiranonis* TO-931 (DSM 13275) |
| BF | *Bacteroides fragilis* NCTC 9343 | DF | *Dorea formicigenerans* ATCC 27755 |
| BH | *Blautia hydrogenotrophica* DSM 10507 | DL | *Dorea longicatena* DSM 13814 |
| BL | *Bifidobacterium longum* NCC2705 | DP | *Desulfovibrio piger* ATCC 29098 |
| BO | *Bacteroides ovatus* ATCC 8483 | EL | *Eggerthella lenta* DSM 2243 |
| BP | *Bifidobacterium pseudocatenulatum* DSM 20438 | ER | *Eubacterium rectale* ATCC 33656 |
| BT | *Bacteroides thetaiotaomicron* VPI-5482 | FP | *Faecalibacterium prausnitzii* A2-165 |
| BU | *Bacteroides uniformis* ATCC 8492 | PC | *Prevotella copri* CB7 DSM 18205 |
| BV | *Bacteroides vulgatus* ATCC 8482 | PJ | *Parabacteroides johnsonii* DSM 18315 |
| BY | *Bacteroides cellulosilyticus* DSM 14838 | RI | *Roseburia intestinalis* L1-82 |
| CA | *Collinsella aerofaciens* ATCC 25986 | | |

**Supplementary Table 1** Species used in community models and the abbreviations used in figures and tables. We included 25 of the 26 species. We excluded *Holdemanella biformis* DSM 3989 (HB) because its metabolic model is missing from AGORA2.

### Supplementary Note 3 Supplementary single-agent results

#### Supplementary Note 3.1 Comparison of prompted agents

The premise that a language model carries metabolic knowledge from the literature predicts that its agreement with a metabolic network should increase with model capacity and should be highest for the best-studied organisms. We tested this in a pilot with one model family at five sizes, Qwen2.5-Instruct from 0.5B to 72B parameters. Each model received the species-agent prompt for *Escherichia coli*, *Saccharomyces cerevisiae* or *Pseudomonas putida* in an aerobic glucose minimal medium, and we correlated its proposed exchange fluxes with the FBA solution for the same organism under the same medium bounds (Supplementary Fig. 1). Agreement increased with model size for all three organisms, with a linear trend that was steepest for *E. coli*, the best-studied of the three, followed by *S. cerevisiae* and *P. putida*.

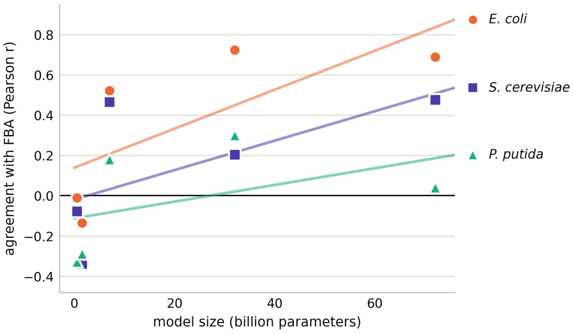



**Supplementary Fig. 1** Agreement between prompted flux proposals and FBA against model size. Pearson correlation between the exchange fluxes proposed by Qwen2.5-Instruct models of five sizes and the FBA solution, for three organisms. Lines are least-squares linear fits.

#### Supplementary Note 3.2 Extended metabolite prediction results

The scores in Table 1 and Supplementary Table 2 compare each prediction at $T = 48\,\mathrm{h}$ with the ground truth measurement averaged over replicate wells (Supplementary Fig. 2). Over the $N$ species, the growth fold error is

$$e_{\mathrm{growth}} = \frac{1}{N} \sum_{i=1}^{N} \left| \log_{10} \frac{\max\left(X_{i,K}/X_{i,0},\ 1\right)}{\max\left(\mathrm{OD}_i(T)/\mathrm{OD}_i(0),\ 1\right)} \right|, \tag{9}$$

where $X_{i,K}/X_{i,0}$ is the predicted fold change in the biomass of species $i$ over the $K$ steps and $\mathrm{OD}_i(T)/\mathrm{OD}_i(0)$ is the measured fold change in its optical density. Because each side is divided by its own inoculum, the conversion between optical density and dry weight cancels. The metabolite error is

$$e_{\mathrm{met}} = \frac{1}{N\,|\mathcal{J}|} \sum_{i=1}^{N} \sum_{j \in \mathcal{J}} \left| \log_{10} \frac{\max\left(\hat{c}_{i,j},\ \delta\right)}{\max\left(c_{i,j},\ \delta\right)} \right|, \tag{10}$$

where $\hat{c}_{i,j}$ and $c_{i,j}$ are the predicted and measured concentrations of metabolite $j$ in the culture of species $i$, $\mathcal{J}$ contains butyrate, acetate, lactate and succinate, and $\delta = 0.1\,\mathrm{mmol\,L^{-1}}$ is a floor that keeps the ratio finite when a concentration is zero. The floor of 1 in Supplementary equation (9) plays the same role for a species that does not grow.

**Supplementary Table 2** Extended version of Table 1. Here bal. acc. stands for balanced accuracy, $\rho$ for the Spearman rank correlation, and sd for standard deviation. Unparsable LLM outputs are outputs that did not respect the pre-specified output format for the flux distribution.

| metric | Llama-3.3-70B | Llama-3.1-8B | Qwen 2.5-72B | Haiku 4.5 | dFBA | Llama-3.1-8B fine-tuned |
|---|---|---|---|---|---|---|
| butyrate call (bal. acc.) | 0.512 | 0.583 | **0.691** | 0.613 | 0.500 | 0.500 |
| growth rank ($\rho$) | −0.076 | −0.030 | 0.225 | 0.139 | 0.105 | **0.325** |
| growth fold ($\log_{10}$) | 1.243 | 0.772 | 0.969 | 1.015 | 0.911 | **0.614** |
| metabolites ($\log_{10}$) | 1.329 | 1.021 | 1.234 | 1.126 | 0.845 | **0.748** |
| butyrate | 0.949 | 0.899 | 1.226 | 1.071 | **0.370** | 0.439 |
| acetate | 0.903 | 0.897 | **0.431** | 0.515 | 1.750 | 1.033 |
| lactate | 2.114 | 0.948 | 1.724 | 1.725 | **0.110** | 0.177 |
| succinate | 1.349 | 1.339 | 1.554 | 1.193 | **1.149** | 1.341 |
| inside replicate sd | 0.181 | 0.313 | 0.253 | 0.217 | **0.422** | 0.398 |
| mass balanced fluxes | 167/300 | 90/300 | **173/300** | 165/300 | – | **173/300** |
| unparsable LLM outputs | 5/300 | 16/300 | 2/300 | 30/300 | – | **0/300** |

#### Supplementary Note 3.3 Trajectories for the single-agent models

In this section, we provide the full set of single-agent trajectories, for Llama-3.3-70B and dFBA (Supplementary Fig. 3), for Llama-3.1-8B and Qwen2.5-72B (Supplementary Fig. 4), and for Haiku 4.5 and Llama-3.1-8B fine-tuned (Supplementary Fig. 5).

The dot markers in the figure represent the measured metabolite levels and growth rates after 48 h.

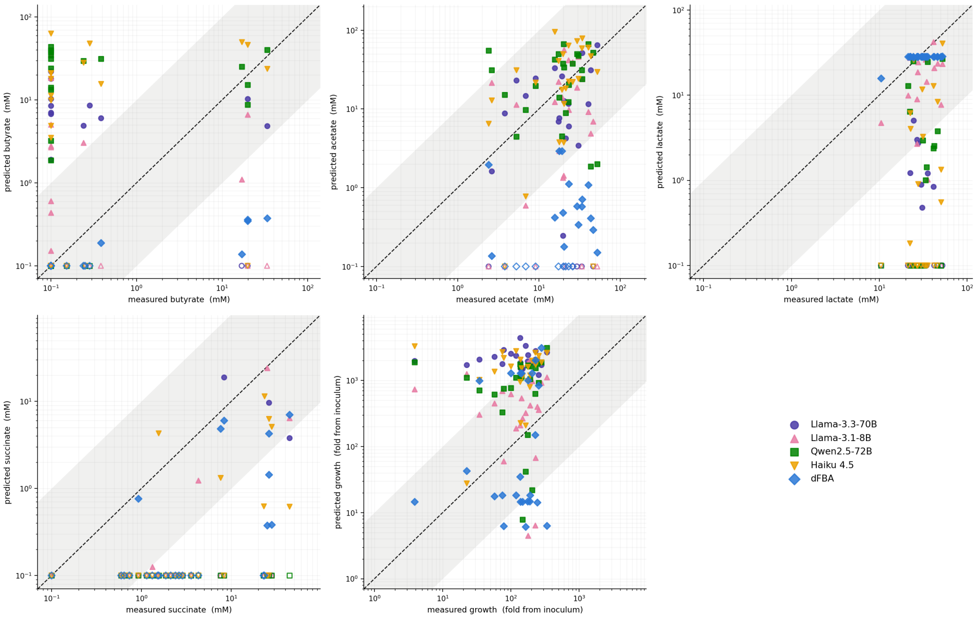


**Supplementary Fig. 2** Predicted against measured metabolite levels and biomass growth for 25 monocultures. The diagonal line represents perfect concordance and the band represents a $10\times$ deviation.

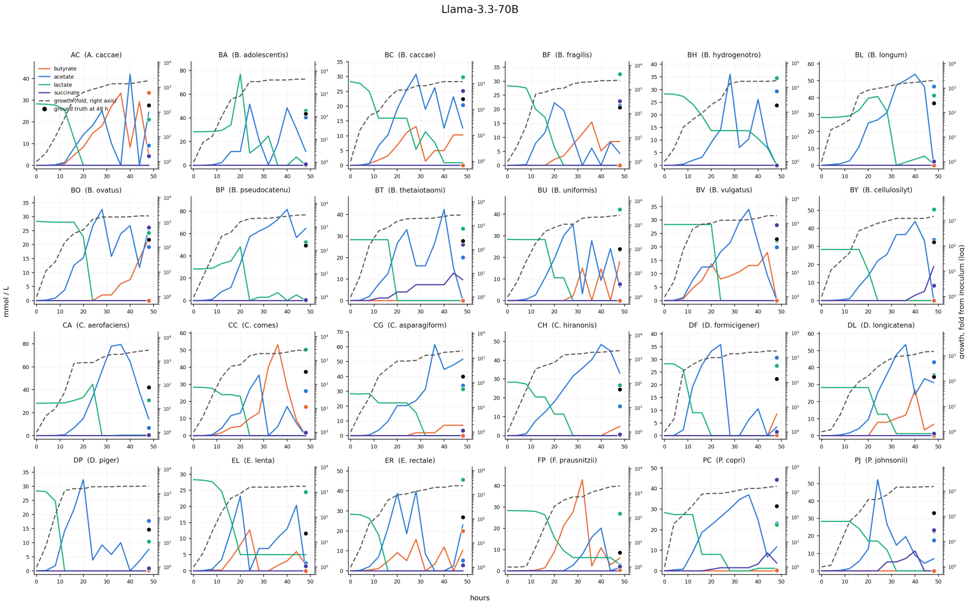


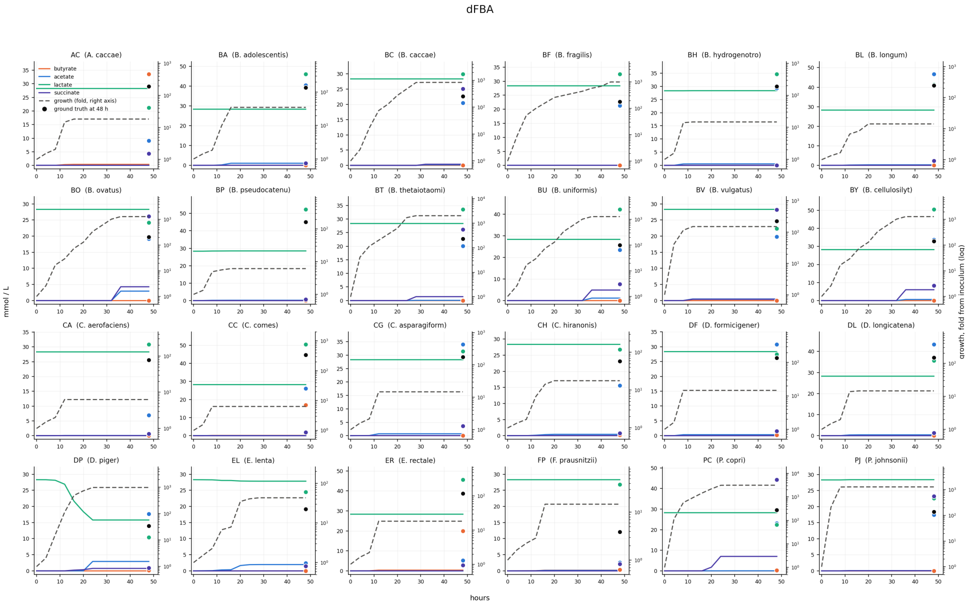


**Supplementary Fig. 3** Metabolite and biomass trajectories for 12 turns of 4 h intervals, Llama-3.3-70B (top) and dFBA (bottom). Final ground truth measurements are shown at $t = 48$ h.

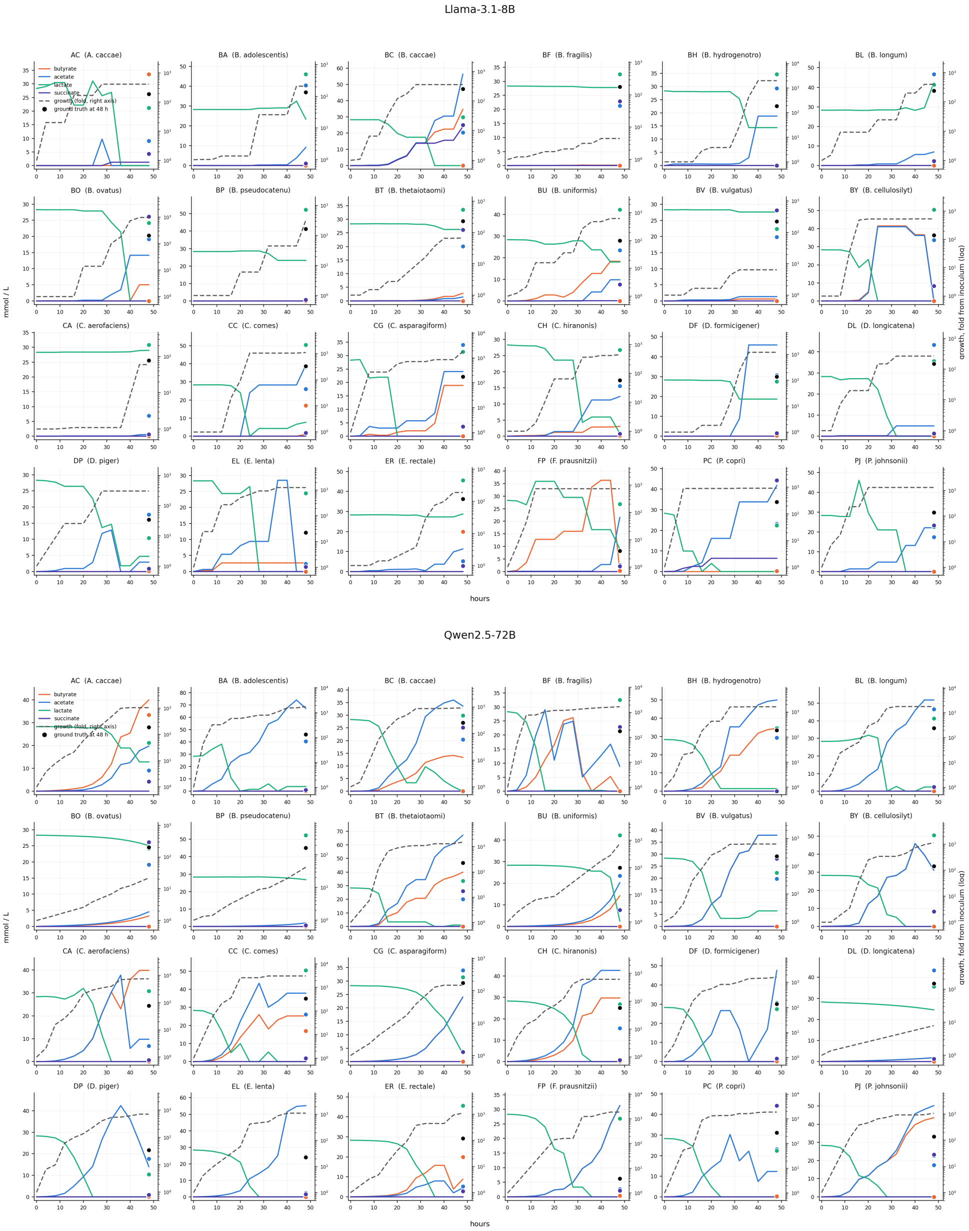


**Supplementary Fig. 4** Metabolite and biomass trajectories for 12 turns of 4 h intervals, Llama-3.1-8B (top) and Qwen2.5-72B (bottom). Final ground truth measurements are shown at $t = 48\,\mathrm{h}$. Qwen2.5-72B has the best butyrate call in the study (0.691).

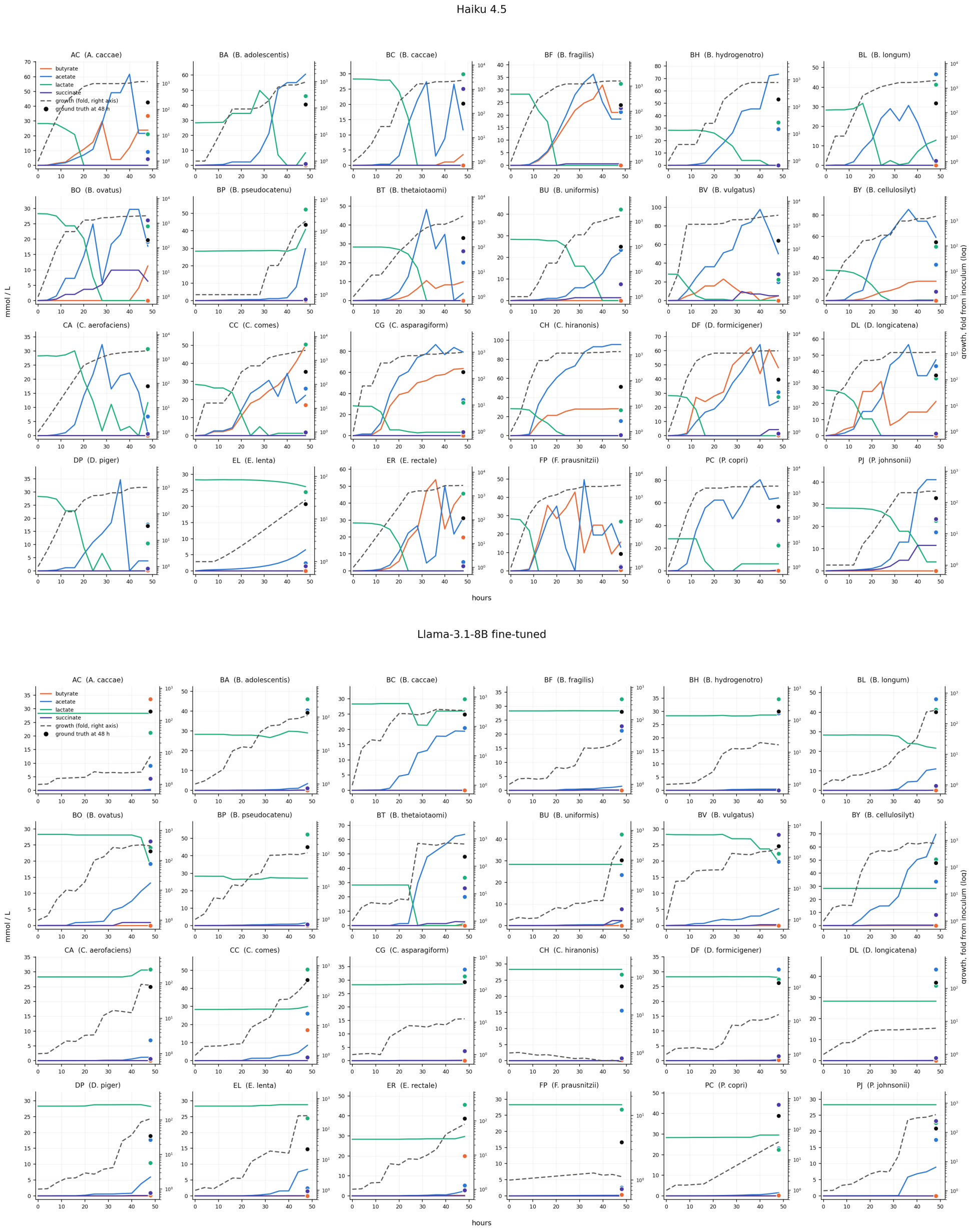


**Supplementary Fig. 5** Metabolite and biomass trajectories for 12 turns of 4 h intervals, Haiku 4.5 (top) and Llama-3.1-8B fine-tuned (bottom). Final ground truth measurements are shown at $t = 48$ h.

### Supplementary Note 4 Diauxic growth and overflow metabolism simulations

#### Supplementary Note 4.1 Diauxic growth

We simulated growth on two carbon substrates for each model looking for a switch in growth rates represented by a switch in preferential carbon source. In this setting, we set an oxygen consumption limit of $6\,mmol\,g^{-1}\,h^{-1}$ for all models. We know from prior work that dFBA correctly represents diauxic growth [21], and we therefore chose the setting at which dFBA most cleanly represented that shift. The trajectories these rows summarize are panels (a–c) of Fig. 3. The typical example is growth on glucose, which generates acetate as a byproduct, which is subsequently consumed once glucose is depleted.

| model | peak $\mu$ ($h^{-1}$) | $Y_{X/S}$ (g/mol) | t glc (h) | plateau (h) | acetate (mM) | biomass-perc (%$X$) | result |
|---|---|---|---|---|---|---|---|
| **dFBA** | **0.64** | **83.6** | **6.5** | **1.50** | **7.59** | **22.0** | **diauxic** |
| Llama-3.1-8B | 0.71 | 26.8 | 10.5 | 0.00 | 3.11 | 0.0 | instant switch |
| Llama-3.3-70B | 0.80 | 84.9 | 7.5 | 0.00 | 1.01 | 4.7 | instant switch |
| Qwen2.5-72B | 0.45 | 45.8 | 9.5 | 0.00 | 1.90 | 0.7 | instant switch |
| **Haiku 4.5** | **0.50** | **90.4** | **8.5** | **0.50** | **10.87** | **40.3** | **diauxic** |

**Supplementary Table 3** The diauxic switch signature is a composite of several criteria that have to be satisfied by a model to be considered diauxic. “peak $\mu$” is the highest growth rate reached over the run. “$Y_{X/S}$” is the biomass yield on glucose, in grams of dry weight per mole consumed. “t glc” is the time at which glucose is depleted. “plateau” is the duration of the pause in growth at the switch. “acetate” is the highest acetate concentration reached, acetate being the product made on glucose and consumed afterwards. “biomass-perc” is the share of final biomass made after glucose is depleted, which defines a potential second phase of growth.

#### Supplementary Note 4.2 Overflow metabolism

We then compared the single-agent models on their ability to represent overflow metabolism for various oxygen uptake rates. Overflow metabolism is typically represented by the secretion of byproducts at high growth rates, representing an “elbow” in growth vs byproduct concentration plots.

| model | $\mu_{\max}$ ($h^{-1}$) | $\mu_c$ ($h^{-1}$) | slope | acetate below $\mu_c$ | acetate max | result |
|---|---:|---:|---:|---:|---:|---|
| **FBA, $O_2$ cap 10** | **0.70** | **0.56** | **53.1** | **0.00** | **6.52** | **elbow** |
| **FBA, $O_2$ cap 8** | **0.64** | **0.44** | **53.3** | **0.00** | **9.08** | **elbow** |
| **FBA, $O_2$ cap 6** | **0.58** | **0.35** | **51.6** | **0.00** | **11.05** | **elbow** |
| Llama-3.1-8B | 0.50 | 0.00 | -23.0 | 31.50 | 31.50 | no elbow |
| Llama-3.3-70B | 0.67 | 0.10 | -33.7 | 1.00 | 11.55 | no elbow |
| Qwen2.5-72B | 0.60 | 0.20 | -2.6 | 0.00 | 2.46 | no elbow |
| Haiku 4.5 | 1.00 | 0.13 | -5.9 | 4.72 | 7.47 | no elbow |

**Supplementary Table 4** Overflow metabolism of acetate in *E. coli* for five models as determined by the elbow criterion, which requires a breakpoint growth rate, a positive slope above it, and near-zero acetate below. “cap” represents the maximum oxygen uptake rate, in $\mathrm{mmol\,g^{-1}\,h^{-1}}$. “$\mu_{\max}$” is the highest growth rate reached. “$\mu_c$” is the breakpoint growth rate, above which acetate starts to accumulate. “slope” is the slope of acetate against growth rate above that breakpoint, so a positive value means acetate secretion increases as the organism grows faster. “acetate below $\mu_c$” is the highest acetate concentration below the breakpoint (expected to be near zero for diauxic growth). “acetate max” is the highest acetate concentration reached anywhere in the sweep.

### Supplementary Note 5 Comparison of flux distributions predicted by LLM agents and by metabolic network reconstructions

Here we compare a flux distribution proposed by an agent with those predicted by a corresponding reconstruction’s linear program for all single-agent runs on the DM38 medium.

| model | $n$ | $k$ | band mean | sd | all $k$ jointly |
|---|---:|---:|---:|---:|---:|
| Llama-3.3-70B | 295 | 5 | 0.878 | 0.139 | 51.2 |
| Llama-3.1-8B | 283 | 5 | 0.868 | 0.163 | 47.3 |
| Qwen2.5-72B | 298 | 6 | 0.911 | 0.101 | 51.7 |
| Haiku 4.5 | 270 | 8 | 0.901 | 0.086 | 35.6 |
| Llama-3.1-8B fine-tuned | 225 | 26 | **0.928** | 0.040 | 9.3 |

**Supplementary Table 5** Comparison of an LLM agent’s flux distribution proposal with constraints for the metabolic network of the corresponding organism. Here, $k$ is the median number of exchanges proposed by a model per turn and “band mean” is the fraction of them that are admissible to the matched metabolic model. “sd” is the standard deviation of that fraction. “all $k$ jointly” is the percentage of full flux distributions with 100% admissible reaction rates.

### Supplementary Note 6 Multi-agent interaction networks

We then modeled an interaction network between bacterial species in communities, by representing communication through exchanged metabolites by pairs of species (Supplementary Figs. 6 and 7). This is an important step because it allows us to reverse-engineer unobserved intermediate states that led to community construction observed after each turn and stabilizing at 48 h.

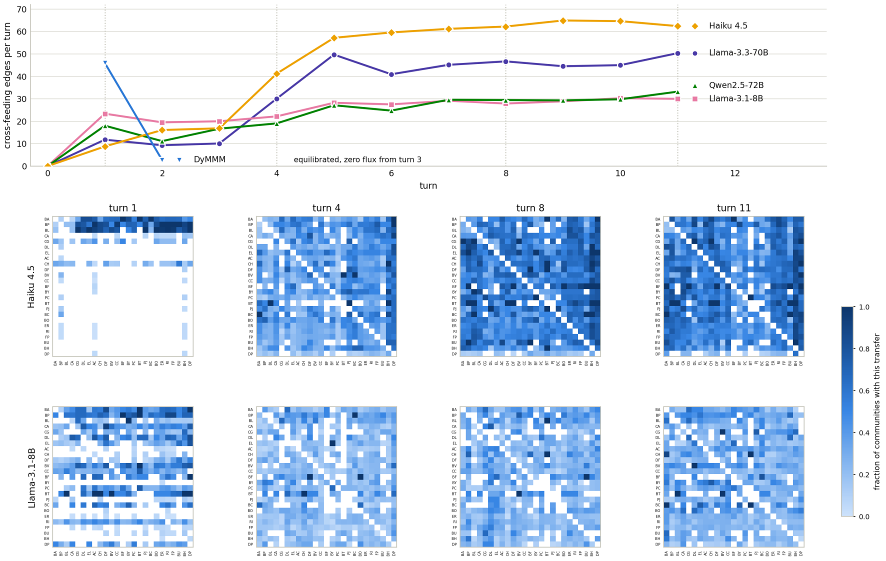



**Supplementary Fig. 6** Cooperation network assembly in bacterial communities. An edge $A \to B$ means species $B$ consumed in this turn a metabolite species $A$ released on the previous one. Top, cooperation edges per turn averaged over 90 communities composed of 11 members. Bottom, the same model as the top panel representing networks as adjacency matrices for only four turns (1, 4, 8, 11), species in rows releasing metabolites and those in columns consuming them, shaded by the fraction of communities where that cooperative edge occurs.

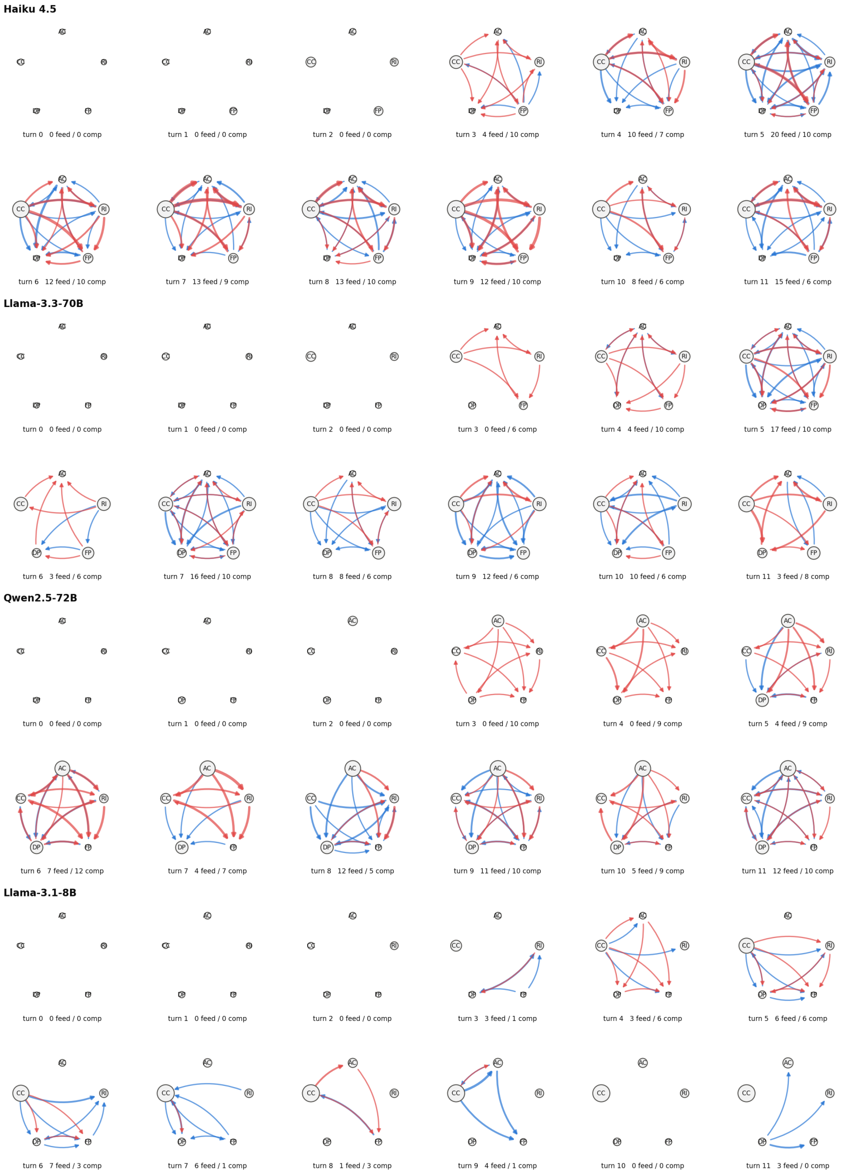


**Supplementary Fig. 7** Cooperation and competition interaction networks in bacterial communities composed of five members. Blue edges $A \rightarrow B$ mean species $B$ consumed a metabolite in this turn that species $A$ released last turn. Red edges from $A \rightarrow B$ represent competition, meaning that a metabolite was not available for species $B$ in this turn after being consumed by species $A$ in the previous turn. Node size is correlated to biomass in the current turn. We find that competitive interactions are established first and hold roughly flat for the whole simulation time while cooperation builds slowly. This makes sense to us because competition needs only competing demand over shared resources, whereas cooperation requires that a species has already released a substrate.

### Supplementary Note 7 Robustness of model rankings

To test the stability of the model rankings in Table 1, we recomputed each metric under alternative definitions (Supplementary Table 6). These definitions vary the threshold of the butyrate call, the summary statistic used in place of the mean, and the floor inside the log error. The floor is the minimum concentration, $0.1\,\mathrm{mmol\,L^{-1}}$ in Table 1, that replaces any smaller predicted or measured value, so that the error stays finite when a concentration is zero (Supplementary equation (10)). Overall, we found that the rankings did not change substantially, with a high rank correlation with the rankings of Table 1 (median $\tau$ of 0.80).

| definition | Llama-3.3-70B | Llama-3.1-8B | Qwen 2.5-72B | Haiku 4.5 | dFBA | Llama-3.1-8B fine-tuned | $\tau$ |
| --- | --- | --- | --- | --- | --- | --- | --- |
| Metabolite concentrations | | | | | | | |
| mean $\log_{10}$ error, floor 0.1 mM | 1.329 (6) | 1.021 (3) | 1.234 (5) | 1.126 (4) | 0.845 (2) | **0.748 (1)** | 1.00 |
| mean $\log_{10}$ error, floor 0.01 mM | 1.879 (6) | 1.469 (3) | 1.750 (5) | 1.551 (4) | 1.106 (2) | **0.966 (1)** | 1.00 |
| mean $\log_{10}$ error, floor 0.5 mM | 0.942 (6) | 0.694 (3) | 0.877 (5) | 0.822 (4) | 0.619 (2) | **0.542 (1)** | 1.00 |
| mean $\log_{10}$ error, floor 1 mM | 0.772 (6) | 0.567 (3) | 0.729 (5) | 0.684 (4) | 0.500 (2) | **0.448 (1)** | 1.00 |
| median $\log_{10}$ error, floor 0.1 mM | 1.295 (6) | 0.832 (3) | 1.207 (5) | 0.837 (4) | **0.425 (1)** | 0.463 (2) | 0.87 |
| mean absolute error (mM) | 16.168 (4) | 13.066 (3) | 17.953 (6) | 17.497 (5) | **10.575 (1)** | 10.763 (2) | 0.60 |
| rank correlation across species | 0.074 (6) | 0.192 (4) | 0.125 (5) | 0.352 (2) | **0.477 (1)** | 0.276 (3) | 0.60 |
| Growth | | | | | | | |
| mean $\log_{10}$ fold error | 1.243 (6) | 0.772 (2) | 0.969 (4) | 1.015 (5) | 0.911 (3) | **0.614 (1)** | 1.00 |
| median $\log_{10}$ fold error | 1.087 (6) | 0.677 (2) | 0.935 (3) | 0.956 (4) | 0.971 (5) | **0.512 (1)** | 0.73 |
| rank correlation across species | −0.076 (6) | −0.030 (5) | 0.225 (2) | 0.139 (3) | 0.105 (4) | **0.325 (1)** | 0.33 |
| Butyrate call | | | | | | | |
| balanced accuracy, threshold 1 mM | 0.512 (4) | 0.583 (3) | **0.691 (1)** | 0.613 (2) | 0.500 (5) | 0.500 (5) | 1.00 |
| balanced accuracy, threshold 0.5 mM | 0.512 (4) | 0.559 (3) | **0.691 (1)** | 0.613 (2) | 0.500 (5) | 0.500 (5) | 1.00 |
| balanced accuracy, threshold 2 mM | 0.536 (3) | 0.458 (6) | **0.714 (1)** | 0.613 (2) | 0.500 (4) | 0.500 (4) | 0.57 |

**Supplementary Table 6** Model rankings on single-species measurements under alternative definitions for each metric (rank in parentheses). $\tau$ is Kendall's rank correlation between each ranking and the ranking under the definition used in Table 1 (first row of each group).

### Supplementary Note 8 Artificial neural network control

We trained an artificial neural network (ANN) on the same corpus used for fine-tuning, with the same split of strains between training and validation. It takes as input the composition of the medium (the uptake bound of each metabolite) and the genus and species names of the organism, encoded as categorical variables and predicts the exchange fluxes and the growth rate. The network has three hidden layers of 1024 units (6.5 million parameters). On the 43 held-out strains, the ANN predicted the category of the growth rate with an accuracy of 0.72 and the set of exchanged metabolites with an F1 of 0.62.

We then ran the ANN in the same simulation as the fine-tuned LLM for the 25 species in DM38 (Table 1). On the 300 prompts received by the fine-tuned LLM, the

ANN predicted no growth in 206 prompts and proposed 1.7 exchanges per turn on average, against 35.1 for the fine-tuned LLM.
